# MetaClock unifies epigenetic aging clocks for improved prediction of chronological and biological age

**DOI:** 10.64898/2026.12.01.770688

**Authors:** Yinuo Cheng, Eric D. Sun

## Abstract

Aging is a complex and multi-factorial process, making it challenging to reliably measure and track. Epigenetic aging clocks, which are machine learning models trained on DNA methylation features to predict chronological or biological age, have become an increasingly popular approach for developing biomarkers of aging. Over the past decade, many independent epigenetic aging clocks have been proposed and evaluated in both biomedical and biological contexts. However, since different epigenetic aging clocks can often produce very different and even contradictory outputs, there is a need for robust frameworks to integrate outputs from multiple different epigenetic aging clocks. Here we introduce MetaClock, an ensemble meta-learning framework that unifies a large compendium of state-of-the-art epigenetic aging clocks to achieve improved prediction of both chronological age and functionally meaningful physiological age with enhanced consistency and interpretability. We further show that MetaClock provides substantial improvements for generalization of epigenetic aging clocks to new contexts, particularly in settings where existing data are scarce such as for new DNA methylation array platforms, less profiled tissue types, or understudied biological species. MetaClock is also more predictive of mortality and better reflects accelerated aging in age-associated disease conditions. Finally, large-scale application of MetaClock reveals interventions and exposures with putative effects on human aging in different contexts. MetaClock presents a lightweight but highly generalizable machine learning framework that can serve to elevate the accuracy and reliability of aging clocks and accelerate biomedical and biological advances in aging research.

## Introduction

Aging is a complex biological process that contributes to an increasing risk for a broad range of chronic diseases^1,2^. Due to the complexity of aging, biomarkers composed of multiple measurements can provide a more holistic portrayal of biological aging. Many recent approaches for building composite biomarkers have relied on aging clocks, which are machine learning models trained using high-dimensional biological data to estimate an individual’s chronological age or an alternative aging-relevant metric such as frailty or mortality risk. Aging clocks have emerged as powerful tools in aging research because they provide a quantitative measure of biological aging, often referred to as “biological age,” which may differ substantially from chronological age. Of particular note has been the development of epigenetic aging clocks, which are arguably the most well-represented of these types of models and are trained on DNA methylation array data^3–5^. Early models such as the Horvath pan-tissue clock and Hannum blood clock were designed primarily to predict chronological age, whereas later models GrimAge and DNAm PhenoAge incorporated mortality-related or clinical phenotypes to better capture biological aging^3,4,6,7^.

Epigenetic aging clocks have been shown to reflect the experimentally observed effects of many pathological states and therapeutic interventions on aspects of biological aging and function. For instance, exposure to deleterious conditions such as smoking, obesity, or chronic disease often results in accelerated aging as measured by aging clocks^6–9^. Conversely, interventions that are known to improve healthspan, such as calorie restriction, exercise, or pharmacological interventions like metformin, have been predicted to be rejuvenating by epigenetic aging clocks^10,11^. However, there can be considerable heterogeneity in these predictions of intervention effects across different epigenetic aging clocks when applied to the same underlying intervention datasets. For example, certain epigenetic aging clocks report large rejuvenation effects in response to calorie restriction, a well-known intervention with established effects in animal models^12^, while other epigenetic aging clocks show little to no effect or even apparent age acceleration^10^. This discordance creates ambiguity in the interpretation of results and limits the utility of epigenetic aging clocks in comparative or translational studies.

This variability in aging clocks underscores the need for a modeling framework that can combine multiple epigenetic clock predictions into a unified output. Here, we introduce MetaClock, an ensemble meta-learning framework that integrates the outputs of existing aging clocks. MetaClock learns to combine individual model predictions to overcome their limitations while preserving their complementary strengths. We show that MetaClock can produce a more accurate and robust measure for both chronological age and functional or biological age (referred to as “physiological age”) than existing state-of-the-art models. MetaClock-driven physiological age estimates are highly predictive of mortality and aging-associated disease effects. Furthermore, the MetaClock enables data-efficient, few-shot generalization of epigenetic aging clocks to new contexts, including rare species and populations, new DNA methylation array platforms, and different tissue types. To our knowledge, MetaClock is the first aging clock framework to enable few-shot generalization, thus greatly expanding the application domain for aging clocks. Finally, we deploy MetaClock at scale to nominate potential rejuvenating and age-accelerating interventions from a large-scale compendium of human intervention datasets.

## Results

### MetaClock-chronological outperforms existing approaches

Independent epigenetic aging clocks are typically trained on datasets that cover different cohorts, tissue types, and technological platforms, while also leveraging different modeling principles and approaches. As such, different epigenetic aging clocks capture distinct yet complementary aging-related signals. We develop MetaClock, an ensemble meta-learning framework that integrates the predictions from multiple existing epigenetic aging clocks (referred to as component aging clocks), to exploit this diversity in epigenetic aging clocks and build more robust predictors for both chronological age and functionally meaningful physiological age (Fig. 1a). The MetaClock framework proceeds as follows. In the first stage, beta values from a DNA methylation array dataset are taken as input and passed through multiple component aging clocks, and the resulting prediction outputs from these component aging clocks are concatenated into a feature vector for the MetaClock predictions. In the second stage, this feature vector serves as input to an ensemble meta-learning model (MetaClock) that is trained to predict the target label (chronological age or physiological age). The ensemble meta-learning model is not restricted to a particular model architecture, and we explore multiple supervised and unsupervised approaches for the second stage of the MetaClock (see Methods).

**Figure 1:**
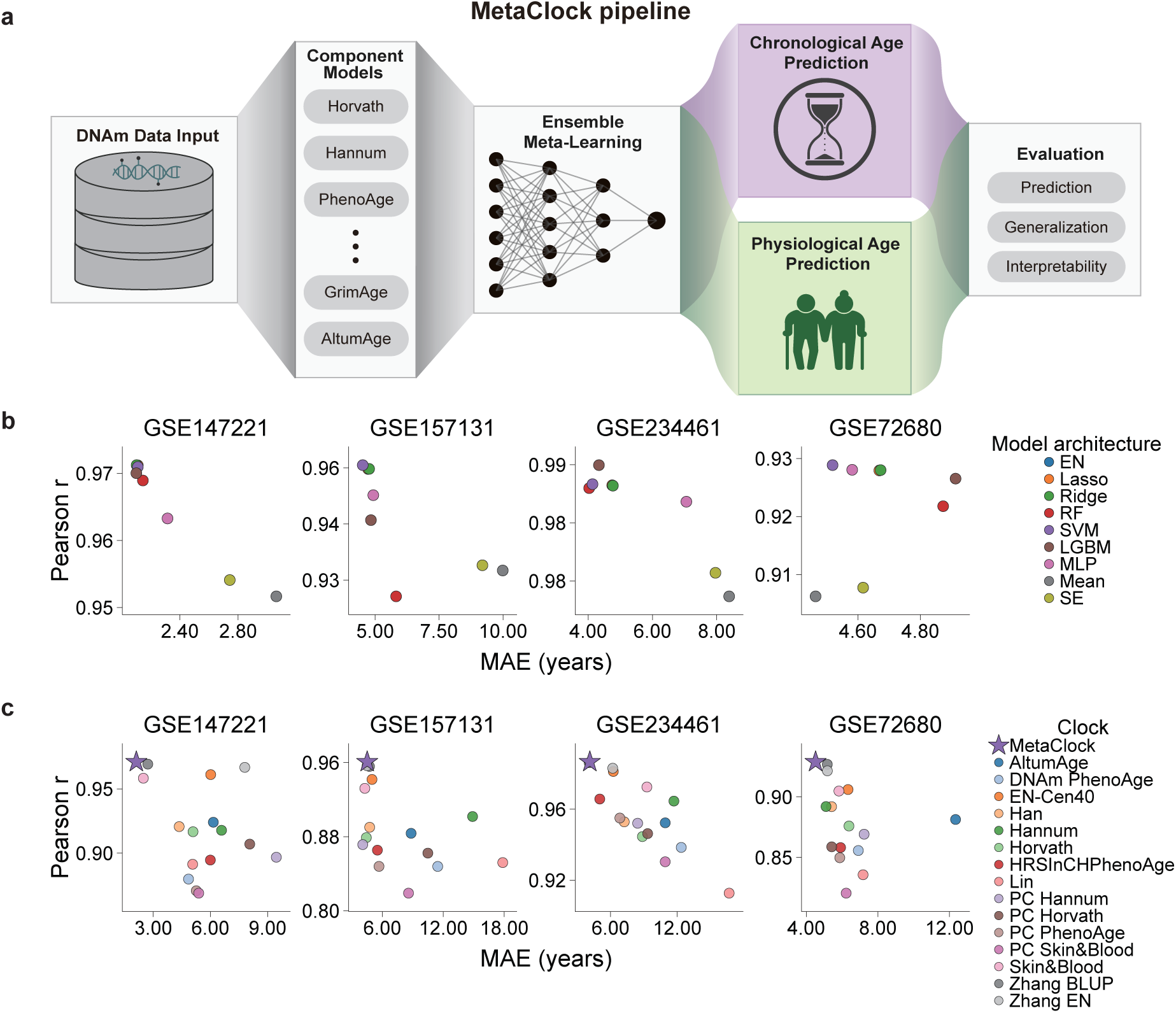
MetaClock framework and chronological age prediction. **a,** Schematic overview of MetaClock. **b,** Comparison of performance across different model architectures using the mean absolute error (MAE) and Pearson’s *r* between predicted chronological age and actual chronological age across four independent test datasets (see Supplementary Table 1): GSE147221 (*n* = 679), GSE157131 (*n* = 1218), GSE234461 (*n* = 245), and GSE72680 (*n* = 422). Each scatter point represents a different MetaClock-chronological architecture. **c,** Comparison of MetaClock-chronological and component aging clocks using the same metrics and datasets as in (b). The purple star denotes MetaClock-chronological, and other scatter points denote component aging clocks.

The most common target label for epigenetic aging clocks is chronological age. As such, we first applied the MetaClock framework to chronological age prediction. Specifically, we trained a specialized MetaClock model referred to as MetaClock-chronological, which leverages 16 unique component aging clocks spanning different modeling approaches^3,4,7,13–21^ to predict human chronological age. To evaluate the performance of MetaClock-chronological, we implemented and benchmarked several representative ensemble meta-learning architectures for chronological age prediction and assessed performance across four independent external datasets that were present in neither the training datasets for MetaClock-chronological models nor any of the training datasets of their component aging clocks. Model performance was quantified by the complementary metrics of mean absolute error (MAE) and Pearson’s correlation coefficient (*r*) between the predicted age and actual age.

To determine which ensemble meta-learning architectures performed the best, we compared several approaches including penalized linear regression, multilayer perceptron (MLP), random forest regression, support vector machine (SVM), LightGBM, and two unsupervised ensembles (Fig. 1b and Supplementary Fig. S1; see Methods for implementation details). Across the four evaluation datasets, all supervised MetaClock-chronological models achieved an average *r >* 0.9 and an average MAE below 5 years. The SVM-based MetaClock-chronological model had the highest average correlation (*r* = 0.962) and the lowest average error (MAE = 3.82 years) across the four evaluation datasets. Supervised MetaClock-chronological models generally outperformed their unsupervised ensemble counterparts, which included uniform (simple) and spectral-weighted averages (Fig. 1b, Supplementary Table 1,2). These results suggest that the MetaClock framework is robust to the choice of supervised meta-learning architecture and generally provides high performance in chronological age prediction.

To determine whether MetaClock-chronological provides consistent improvements in performance compared to component aging clocks (i.e., existing state-of-the-art epigenetic aging clocks), we further compared the performance of the SVM-based MetaClock-chronological model with that of each of its 16 component aging clocks. MetaClock-chronological generally outperformed its component aging clocks across the four evaluation datasets, with mostly lower MAE and higher *r* than the component aging clocks, and the results are not restricted to specific model architectures (Fig. 1c; Supplementary Fig. S1, Supplementary Table 2). We then investigated the robustness of the relative MetaClock performance to the composition of the underlying component aging clocks. To test this, we selected the three best-performing component aging clocks based on MAE across the four test datasets, removed them successively, and retrained MetaClock-chronological on the remaining component aging clock predictions after each removal. In this setting, across all four evaluation datasets and successive removal of component aging clocks, the retrained MetaClock-chronological models consistently matched or outperformed most of the retained component aging clocks (Supplementary Fig. S2a–c). These results suggest that the MetaClock can tolerate changes in its component set without relying on a single high-performing clock. Most importantly, this property of the MetaClock enables it to continually and adaptively improve in performance as new epigenetic aging clocks are introduced in the future.

### MetaClock-chronological rapidly generalizes to new contexts

In addition to improved predictive performance, we hypothesized that MetaClock-chronological would also support data-efficient generalization to new technical or biological contexts. This is a key challenge for existing epigenetic aging clocks, which can be fragile when challenged with applications in unseen contexts. Generalization across new technical contexts is desirable as technologies for profiling DNA methylation continue to diversify while the sets of measurements (e.g., CpG sites) often only partially overlap between any two technologies. Likewise, generalization to new biological contexts, such as different tissue types or different species, is desirable since most existing epigenetic aging clocks have been developed for a narrow set of biological contexts and extension to other tissues and species would pave the way towards useful comparative analyses of aging and broader range of potential applications. In both settings, generalization to new contexts with traditional approaches would require the generation of large-scale, age-resolved DNA methylation datasets in these contexts, which can be cost-prohibitive or technically challenging.

In contrast, we posit that the MetaClock framework can enable efficient generalization to new context by leveraging multiple component aging clocks as a strong inductive bias. We therefore evaluated MetaClock in three representative few-shot learning settings spanning underrepresented or completely unseen DNA methylation arrays, tissues, or biological species. In each setting, we compared the few-shot learning performance of two MetaClock-chronological models (Elastic Net-based and SVM-based) with matched baseline models, which used the same model architecture trained directly on the few-shot examples, which maps closely to the most common approach for training new aging clocks (Fig. 2a).

**Figure 2:**
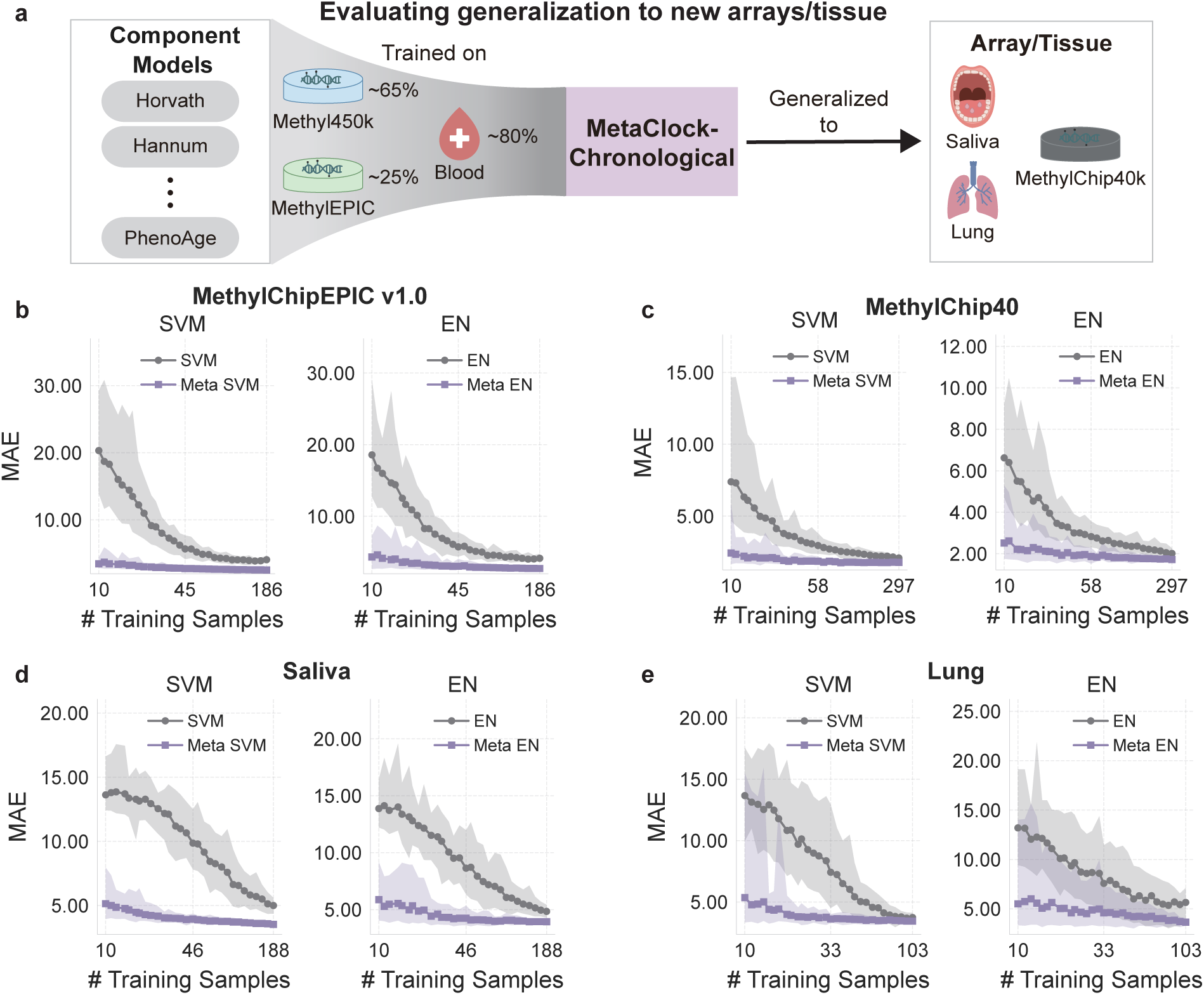
Few-shot generalization across DNA methylation arrays and tissues. **a,** Schematic showing the workflow for few-shot generalization testing across different DNA methylation arrays and tissues. **b-c,** Few-shot generalization performance of MetaClock-chronological compared to a matched baseline approach across different DNA methylation arrays. Performance is measured by the mean absolute error (MAE) between predicted chronological age and actual chronological age across different numbers of training samples. The minimum training sample size was selected as the sample size at which either the MetaClock or baseline model exhibited learning performance, defined by lower held-out MAE than using the naive mean training age as the prediction. Grey circles denote baseline models, and purple squares denote MetaClock-chronological. Lines show the average held-out MAE across 50 sub-samples drawn without replacement at each displayed size (*n* = 50 resamples); shaded regions show empirical 2.5th–97.5th percentiles. **(b),** Infinium MethylationEPIC v1.0 (GSE234461). **(c),** HorvathMammalMethylChip40 (GSE184221). **d-e,** Few-shot generalization performance of MetaClock-chronological compared to a matched baseline approach across different tissues using same setup as in (b-c). **(d),** Saliva (Infinium MethylationEPIC v1.0, GSE232891). **(e),** Lung (Infinium MethylationEPIC v1.0, GSE175458).

First, we evaluated few-shot generalization of MetaClock-chronological on both underrepresented and entirely new DNA methylation arrays. As an underrepresented platform, we tested EPIC-array data, which accounted for a minority of the component aging clock training instances (see Methods for details). Both implementations of MetaClock-chronological generally outperformed the baseline models across all training-set sizes (Fig. 2b, Supplementary Fig. S3a). Next, we tested MetaClock few-shot generalization on MethylChip40 data^22^, which is an entirely unseen array with no component aging clocks trained previously on the array. In this setting, MetaClock-chronological again outperformed the matched direct CpG baselines, particularly when only few training samples were available (Fig. 2c, Supplementary Fig. S3b). As such, MetaClock enables rapid generalization of predictive performance to underrepresented or entirely new technical platforms.

Next, we evaluated whether MetaClock-chronological could generalize across different biological contexts, starting with underrepresented tissue types. Given the limited representation of saliva samples in the component aging clock training data (around 1.9% of total samples, see Methods, Supplementary Table 3), we evaluated few-shot generalization on underrepresented tissue by training the MetaClock-chronological models and baseline aging clocks on different numbers of saliva samples. Across different model architectures and after sufficient training samples, MetaClock-chronological consistently outperformed the corresponding baseline models (Fig. 2d; Supplementary Fig. S3c), suggesting that MetaClock-chronological can support generalization on tissues that are sparsely represented among the component aging clocks. To further test generalization on rare tissue types, we applied MetaClock-chronological to lung tissue (around 0.6% of total samples, see Methods) and observed similar generalization performances with MetaClock compared to baselines in this setting (Fig. 2e; Supplementary Fig. S3d). We also tested MetaClock generalization performance in other tissues (Supplementary Fig. S3e), where MetaClock-chronological generally achieved lower MAE than the baseline models after a sufficient number of training samples is reached or across all numbers of training samples.

Based on these projections, the baseline models, which represent the most common approach for building aging clocks, would require training datasets with substantially more samples from the new context (often 5-10 times more, Fig. 2b-e) to achieve comparable performance to the MetaClock trained on far fewer samples. These results suggest that by leveraging the inductive bias encoded by component aging clocks, the MetaClock can provide a transferable representation that enables few-shot generalization to different technical and biological contexts that are either underrepresented or entirely absent from the original training dataset.

### MetaClock-chronological generalizes across different mammalian species

A key challenge in the comparative and evolutionary study of aging is the lack of generalizable approaches for quantifying aging across different species. This is particularly important because for non-model organisms, it is often exceedingly difficult or even intractable to collect sufficient tissue samples across timepoints to develop traditional aging clocks. To test whether the MetaClock framework can facilitate generalization of aging clocks to unseen biological species, we leveraged DNA methylation data across multiple mammalian species from the Mammalian Methylation Consortium that was generated with the MethylChip40 array^22,23^ (Fig. 3a). Since the original MetaClock-chronological training data was comprised solely of human samples profiled with the Illumina 450K and EPIC arrays, we re-trained new component aging clocks for different mammalian species for cross-species transfer evaluations. To that end, we selected the 10 species with the most samples (*≥* 200) and designed a custom leave-one-species-out evaluation using independent species-specific clocks trained on Mammalian Methylation Consortium data (see Methods). In this setting, MetaClock-chronological generally outperformed the baseline models, especially when few target-species training samples were available (Fig. 3b–d; Supplementary Fig. S4a–j). As expected, after a sufficient number of training samples have been reached for the target species, the baseline aging clock outperforms the MetaClock due to its substantially larger set of features (Fig. 3b–d; Supplementary Fig. S4a–j). Together, these results suggest that the MetaClock framework can enable data-efficient development of epigenetic aging clocks for novel biological species that lack existing aging clocks.

**Figure 3:**
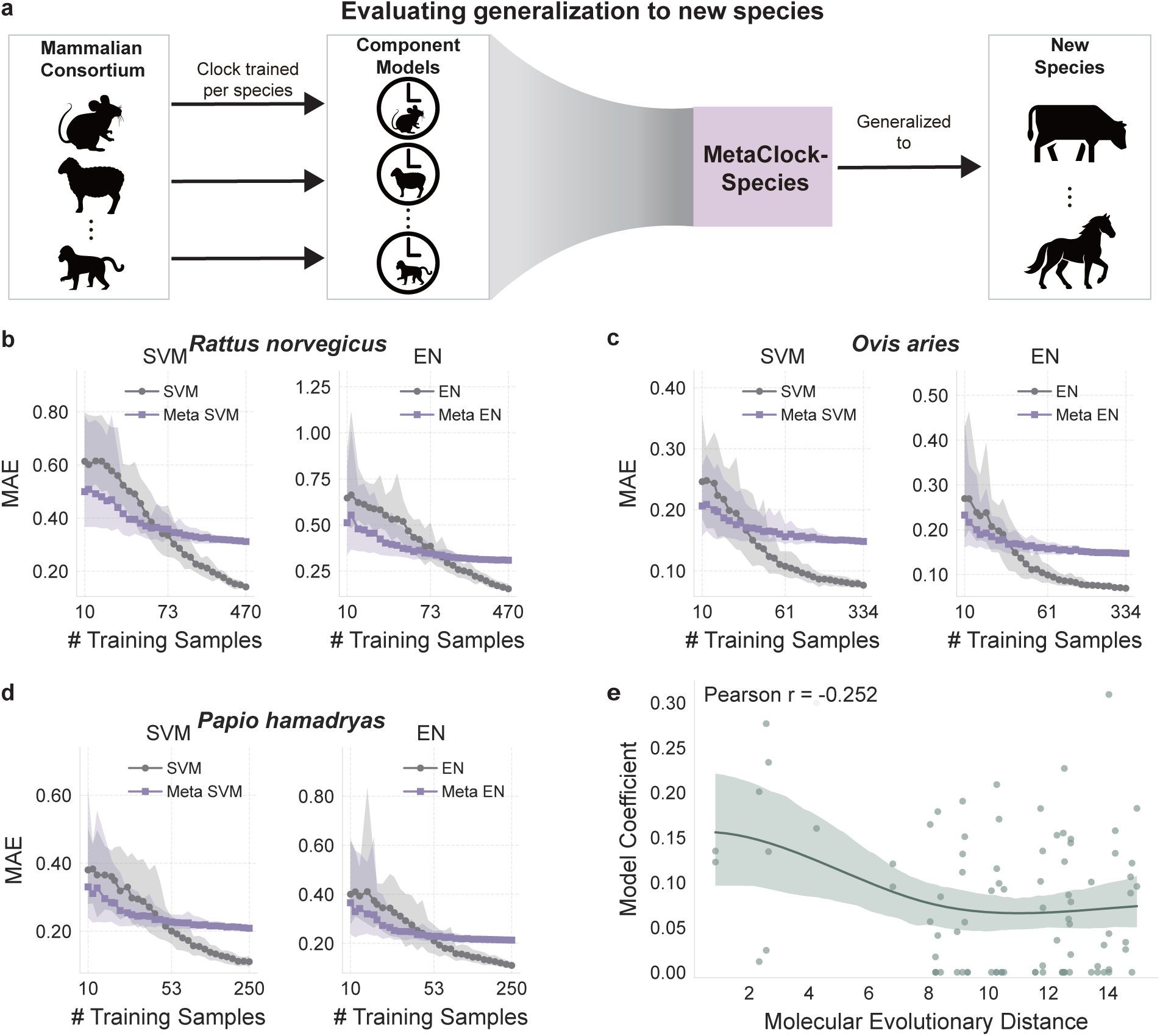
Few-shot generalization across biological species. **a,** Schematic showing the workflow for few-shot generalization testing across different biological species. Component aging clocks are trained independently for component species, and few-shot generalization is assessed on the novel target species. **b-d,** Few-shot generalization performance of MetaClock-chronological compared to a matched baseline approach across different biological species (HorvathMammalMethylChip40, GSE223748). Performance is measured by the mean absolute error (MAE) between predicted log-log transformed relative age and actual log-log transformed relative age across different numbers of training samples. The minimum training sample size was selected as the sample size at which either the MetaClock or baseline model exhibited learning performance, defined by lower held-out MAE than using the naive mean training age as the prediction. Grey circles denote baseline models, and purple squares denote MetaClock-chronological. Lines show the average held-out MAE across 50 subsamples drawn without replacement at each displayed size (*n* = 50 resamples); shaded regions show empirical 2.5th–97.5th percentiles. **(b),** Brown rat (*Rattus norvegicus*). **(c),** Sheep (*Ovis aries*). **(d),** Hamadryas baboon (*Papio hamadryas*). **e,** Relation between patristic distance and all target–component coefficients compiled across generalized MetaClocks for 10 different target species (Pearson’s *r* = *−*0.252, see Methods). Scatter points denote coefficients; trend line was fitted using cubic basis splines with elastic-net regularization, and the shaded region correspond to 95% intervals from 200 bootstrap refits.

Does the cross-species MetaClock-chronological model learn a biologically meaningful and interpretable transfer structure that corresponds to the improved prediction performance? We hypothesize that the MetaClock trained on a target species will incorporate greater contributions from component aging clocks trained on evolutionarily proximal species as compared to evolutionarily distant species. To test this hypothesis, we examined whether the magnitude of coefficients learned by the MetaClock-chronological model for each target species was correlated with the evolutionary distance between the target species and the corresponding component species. For each of the 10 target species, we fitted a target-specific MetaClock constrained to non-negative coefficients across the other 9 component species (see Methods). Across all 10 target species, the component aging clock coefficients were negatively correlated with patristic distance (*r* = *−*0.252) (Fig. 3e), confirming that the MetaClock models tend to assign greater importance to closely related component species. In comparison, component aging clock coefficients were less correlated with orthogonal species properties such as absolute differences in gestation time (*r* = *−*0.126) or absolute differences in maximum lifespan (*r* = *−*0.063) (Supplementary Fig. S5a,b). As such, the MetaClock enables generalization of epigenetic aging clocks to novel, understudied species and does so, in part, by learning evolutionary relationships.

### MetaClock-physiological captures mortality-associated variation in aging

So far, we have shown that MetaClock-chronological robustly improves chronological age prediction. Can the MetaClock also provide more reliable tracking of functional aging? In other words, can the MetaClock provide functionally relevant predictions that are associated with disease, resilience, or mortality? To evaluate the MetaClock in this setting, we trained a specialized MetaClock for biological-age prediction, which we refer to as MetaClock-physiological. The MetaClock-physiological leverages 19 component epigenetic aging clocks that were trained on broad aging-related labels spanning phenotypic age, mortality risk, physiological systems age, intrinsic capacity, and pace-of-aging measures^6,7,16,21,24–28^ (see Methods). Instead of chronological age, we use clinical PhenoAge, a score computed from age and aging-relevant clinical biomarkers^7^, as the training label for MetaClock-physiological. From here on, we refer to the clinical PhenoAge as “physiological age”. We primarily trained and evaluated MetaClock-physiological on DNA methylation data from the Invecchiare in Chianti (InCHIANTI) longitudinal study of human aging^29^, which included all required measures for computing physiological age. We trained MetaClock-physiological to predict physiological age from DNA methylation array data collected from 672 participants in the initial InCHIANTI cohort. As a comparative baseline model, we also trained an Elastic Net model on the same training dataset.

We generated out-of-fold physiological age predictions for MetaClock-physiological and the baseline model using five-fold cross-validation (see Methods). MetaClock-physiological accurately predicted physiological age with an MAE of 3.05 years and Pearson’s correlation coefficient of *r* = 0.969, substantially outperforming the baseline model (MAE of 4.64 years and *r* = 0.934) (Fig. 4a, Supplementary Table 4). In addition to improved accuracy in predicting physiological age, MetaClock-physiological predictions were also more consistent than baseline model predictions as assessed by reproducibility of predictions across repeated DNA methylation measurements from the same individuals in the InCHIANTI study (Fig. 4b). After excluding two component aging clocks that were previously trained on InCHIANTI, MetaClock-physiological still outperforms the baseline model on both metrics (Supplementary Fig. S6). Together, these results suggest that MetaClock-physiological provides both accurate and reproducible predictions of human physiological age.

**Figure 4:**
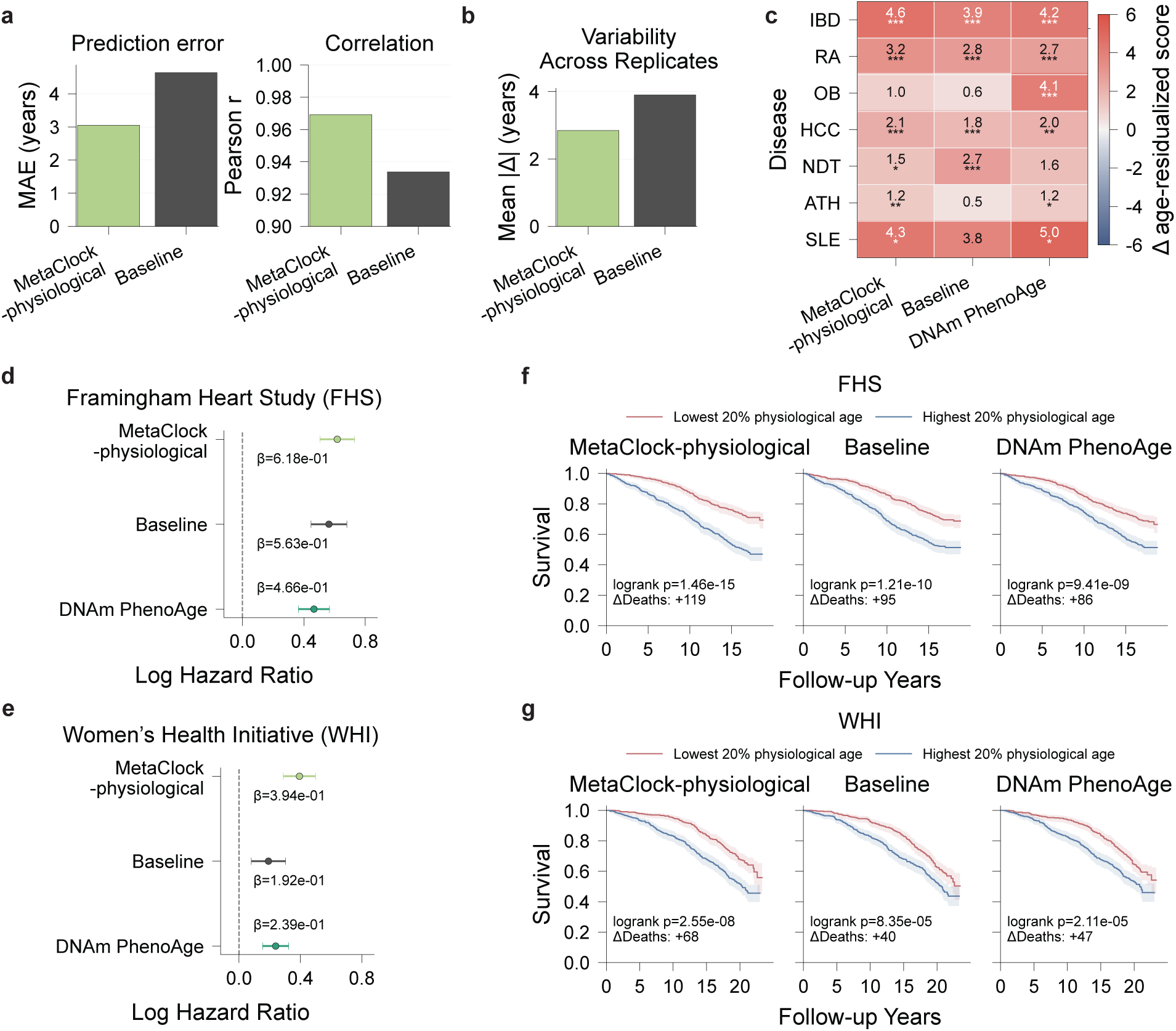
MetaClock-physiological predictions are associated with disease and mortality. **a,** Comparison of physiological age prediction in InCHIANTI participants (*n* = 672) using the MetaClock-physiological and baseline models, where performance is measured using mean absolute error (MAE) and Pearson’s correlation between predicted and actual physiological age. **b,** Variability of model predictions across technical replicates as measured by the mean absolute difference between paired predictions from individuals with repeat DNA methylation measures (*n* = 44). **c,** Association of physiological age prediction with multiple disease conditions as measured by mean differences in age-residualized scores. Two-sided Welch’s *t*-tests were Benjamini–Hochberg corrected. One, two, and three asterisks denote Benjamini–Hochberg corrected *P <* 0.05, *P <* 0.01, and *P <* 0.001 (see Supplementary Table 4). IBD, inflammatory bowel disease; RA, rheumatoid arthritis; OB, obesity; HCC, hepatocellular carcinoma; NDT, neurodegenerative tauopathy; ATH, atherosclerosis; SLE, systemic lupus erythematosus. **d-e,** Log hazard ratios from separate Cox models adjusted for chronological age, sex, and DNA methylation assay laboratory in the Framingham Heart Study and for chronological age and race in the Women’s Health Initiative. Points indicate log hazard ratio *β* estimates and error bars correspond to 95% confidence intervals. For MetaClock-physiological, baseline model, and DNAm PhenoAge, *P* -values are 8.59 *×* 10*^−^*^27^, 3.21 *×* 10*^−^*^21^, and 2.34 *×* 10*^−^*^19^ in FHS; and 1.99 *×* 10*^−^*^13^, 7.62 *×* 10*^−^*^4^, and 3.32 *×* 10*^−^*^8^ in WHI (two-sided Wald test). **(d),** Framingham Heart Study (FHS). **(e),** Women’s Health Initiative (WHI). **f-g,** Kaplan–Meier survival curves for the lowest and highest 20% of each score residualized for the corresponding covariates in (d-e), in FHS (f; *n* = 521 participants per tail) and WHI (g; *n* = 425 participants per tail). Shading shows 95% exponential-Greenwood intervals. Two-sided log-rank *P* -values were 1.46*×*10*^−^*^15^ for MetaClock-physiological, 1.21*×*10*^−^*^10^ for baseline model, and 9.41 *×* 10*^−^*^9^ for DNAm PhenoAge in FHS, and 2.55 *×* 10*^−^*^8^, 8.35 *×* 10*^−^*^5^, and 2.11 *×* 10*^−^*^5^ in WHI. ΔDeaths denotes the number of deaths in the highest 20% minus that in the lowest 20% over follow-up.

We next asked whether MetaClock-physiological predictions track with disease-associated variation in biological aging. To that end, we curated seven external DNA methylation datasets on disease conditions with putative accelerated aging^30–36^ (see Methods). Using these datasets, we calculated the disease-associated age acceleration, which is defined as the difference in age-residualized score between cases and controls (see Methods, Supplementary Table 5). We observed broadly similar disease-associated age-acceleration estimates from MetaClock-physiological and DNAm PhenoAge^7^ across disease conditions (Fig. 4c; see Methods) despite MetaClock-physiological being trained only on the baseline InCHIANTI data. Can MetaClock-physiological predict mortality years in advance? To investigate this, we evaluated association between the predicted physiological age and mortality using external cohorts from Framingham Heart Study (FHS) and Women’s Health Initiative (WHI). In FHS, using a Cox proportional hazards model (see Methods), we observed a higher log hazard ratio for the predictions from MetaClock-physiological (*β* = 0.618) than that from the baseline model (*β* = 0.563) and DNAm PhenoAge (*β* = 0.466) (Fig. 4d). Similarly in WHI, using a Cox proportional hazards model (see Methods), we observed a higher log hazard ratio for predictions from MetaClock-physiological (*β* = 0.394) than either the baseline model (*β* = 0.192) or DNAm PhenoAge (*β* = 0.239) (Fig. 4e). In both external cohorts, MetaClock-physiological predictions exhibited the largest association with future mortality. Furthermore, we compared the follow-up survival of “fast-agers” (top 20% residualized scores, see Methods) and “slow-agers” (bottom 20% residualized scores, see Methods) using Kaplan–Meier statistics (Fig. 4f,g). MetaClock-physiological residualized scores separated individuals into groups with markedly different long-tern mortality (Δdeaths = 119; log-rank *p* = 1.46 *×* 10*^−^*^15^), whereas the baseline model (Δdeaths = 95; *p* = 1.21 *×* 10*^−^*^10^) and DNAm PhenoAge (Δdeaths = 86; *p* = 9.41 *×* 10*^−^*^09^) yielded lesser differences between groups. Altogether, these results suggest that MetaClock-physiological may better capture mortality-relevant variation in DNA methylation measures. Together, these findings suggest that MetaClock-physiological provides a promising new framework for generating mortality-enriched biomarkers of human aging.

In conclusion, MetaClock-physiological enhances the capture of information related to biological aging beyond what is represented in chronological age. Compared with baseline models, MetaClock-physiological more accurately predicts physiological age, detects stronger disease-associated differences in aging across multiple disease conditions, and better captures mortality-associated variations in biological aging. These results present the MetaClock framework as an adaptive framework that can yield clinically relevant physiological age predictions that are competitive with or even exceed current state-of-the-art approaches.

### Large-scale deployment of MetaClock-physiological to screen for novel aging interventions and exposures

Discovering interventions or exposures that can modulate biological aging is a key step towards developing novel rejuvenation strategies and identifying previously unknown adverse or accelerated aging conditions. We therefore asked whether MetaClock-physiological could be used to perform high-throughput computational screening for interventions and exposures with potential effects on aging (Fig. 5a). To guide this computational screening framework, we use the corresponding Δ residualized score in FHS and WHI to quantify the effect of a given intervention or exposure on biological aging by comparing the MetaClock-physiological predictions for treated/exposed subjects to those for control subjects (see Methods). Negative values of Δresidualized score represent slower aging (rejuvenation) under intervention or exposure, whereas positive values represent accelerated aging under intervention or exposure. Using MetaClock-physiological, we discovered 109 exposures in FHS and 46 exposures in WHI with significant putative pro-aging or putative rejuvenating associations (Fig. 5b,c, Supplementary Table 6,7). Included among these discoveries were exposure effects with well-established evidence from prior studies. For example, exercise has been implicated in promoting systemic health and reducing the risk of chronic disease^37^, whereas smoking and alcohol intake have been shown to result in detrimental health effects and increased disease risk^38,39^. Other discovered exposures have some supporting evidence from prior studies for their putative effects on human aging, including adverse effects of red meat intake^40^ and beneficial effects of proanthocyanidins^41^.

**Figure 5:**
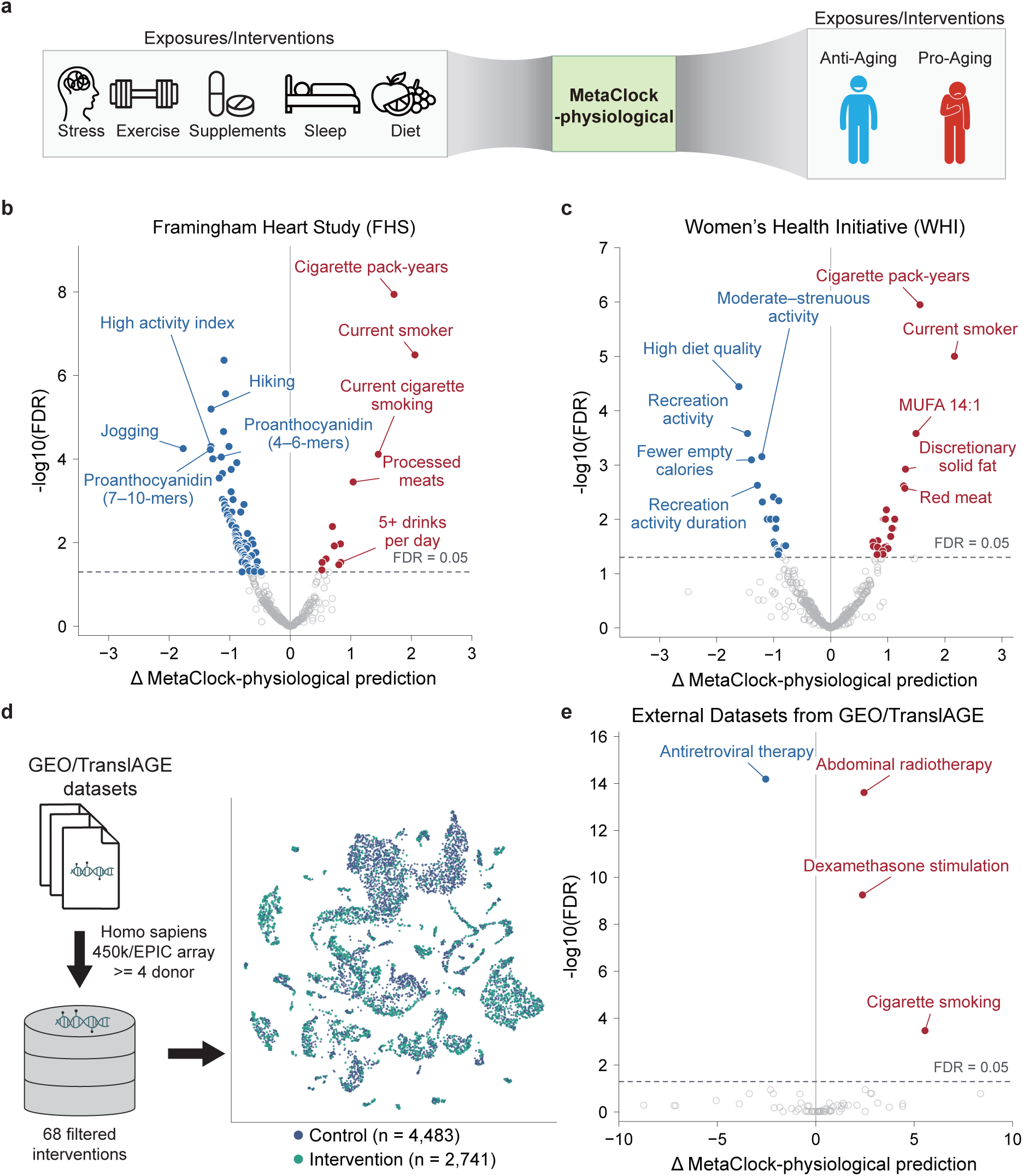
High-throughput in silico screening of putative aging interventions and exposures with MetaClock-physiological. **a,** Schematic overview of FHS and WHI exposures screening pipeline. **b-c,** Volcano plots of FHS and WHI exposures effects on MetaClock-physiological predictions (see Supplementary Table 6,7). Each scatter point represents a different exposure. Blue scatter points denote Δ residualized score *<* 0, and red scatter points denote Δ residualized score *>* 0. Dashed lines mark the 5% false discovery rate (FDR) threshold based on *P* -values adjusted using Benjamini–Hochberg correction within each screening. **(b),** Framingham Heart Study (FHS). **(c),** Women’s Health Initiative (WHI). **d,** Schematic showing the computational pipeline for large-scale screening of interventions from public DNA methylation datasets in the Gene Expression Omnibus (GEO) and TranslAGE platform. **e,** Volcano plot of GEO and TranslAGE intervention effects (see Supplementary Table 8).

Although computational screening in observational studies can reveal associations between exposures and biological aging, causal studies are necessary to identify interventions with rejuvenating or pro-aging effects. To extend the MetaClock screening platform in this direction, we further curated human Illumina 450K and EPIC datasets from the Gene Expression Omnibus (GEO) and TranslAGE platform that contained explicit intervention and control condition annotations^42,43^ (Fig. 5d). After quality control and filtering (see Methods), we retained 68 interventions fielded from across 54 public datasets. Under a Benjamini–Hochberg false-discovery rate (FDR) threshold of 5%, we discovered three interventions with putative effects for significantly accelerated physiological aging (abdominal radiotherapy, dexamethasone, and cigarette smoking) (Fig. 5e, Supplementary Table 8) and one intervention with putative effect for significant rejuvenation (antiretroviral therapy). Under a more permissive threshold of FDR *<* 20%, we discover that green Mediterranean diet has a putative rejuvenating effect while acute stress has a putative pro-aging effect. Across the combined set of putative pro-aging or rejuvenating interventions, several datasets profiled drug-treated cells in specific disease contexts (e.g., the samples in the antiretroviral therapy dataset are from HIV patients, and those in the abdominal radiotherapy dataset are from cancer survivors). This background context underlying these exposures and interventions are critical for interpreting the results of such screens using aging clocks since some interventions may only be rejuvenating in a limited disease or *in vitro* context rather than the healthy *in vivo* context. Overall, MetaClock-physiological provides a useful framework to rapidly screen for putative aging interventions and exposures that can lead towards a prioritized list of candidates for further experimental validation and mechanistic study.

### Multi-level interpretability of MetaClocks

Which DNA methylation features contributed most to MetaClock predictions? The MetaClock framework supports multi-level interpretation through component aging clock coefficients, CpG weights within component aging clocks, and weighted aggregate CpG importance. We ranked the aggregate signed weights and selected the 1,000 largest and 1,000 smallest CpGs separately for MetaClock-chronological and MetaClock-physiological. GREAT analysis used a restricted union background comprising loci from the 27K, 450K, and Infinium MethylationEPIC v1.0 arrays. Enrichment testing was restricted to Gene Ontology Biological Process terms^44–46^. Only lipid droplet fusion was significantly enriched at FDR *<* 0.05, among the bottom 1,000 MetaClock-chronological CpGs. No Gene Ontology Biological Process term reached this threshold for the top MetaClock-chronological CpGs or either MetaClock-physiological foreground (Supplementary Fig. S7).

## Discussion

The MetaClock framework combines predictions from existing epigenetic clocks, which serve as a strong inductive bias, to robustly improve the prediction of chronological age and physiological age. Across few-shot generalization settings on novel or underrepresented platforms, tissues, and species, MetaClock improved prediction while dramatically reducing the number of training samples required for successful refitting of a well-performing aging clock in these contexts. As such, the MetaClock successfully integrates signals from independent component aging clocks, which themselves represent complementary aging-related information learned from distinct cohorts, platforms, tissues, species, and modeling assumptions. Furthermore, MetaClock accurately predicts clinical PhenoAge, a measure of physiological age, more accurately than baseline models that were trained directly on methylation features. Compared to other approaches, MetaClock predictions corresponded to stronger disease-associated age acceleration and were more associated with mortality, suggesting that the MetaClock can aptly capture signals relevant to biological aging. Moreover, the flexible structure of MetaClock enables the systematic screening of potential pro-aging and rejuvenation interventions across broad contexts, which we highlight through large-scale computational screening of 929 interventions and exposures across publicly available datasets and longitudinal aging cohorts.

There are several key limitations to this study, which represent exciting directions for further development and evaluation of the MetaClock. First, we have so far mostly evaluated MetaClock on generalization to new contexts where only one or two covariates are different, and generalization performance is likely to decrease and/or require more training examples for larger contextual differences composed of more than two covariate changes (e.g. different tissue, technological platform and species). Second, the current fixed weighting scheme for the MetaClock may not fully accommodate biological heterogeneity within a dataset. Stratified or sample-specific ensemble learning and meta-learning may permit further improvements where instead of a frozen weighting scheme, the component aging clocks are adaptively combined based on their application context, which can vary across samples in the same dataset. We anticipate that such a model will require a substantially larger training dataset to adequately represent different sample contexts and provide more personalized predictions. Third, evaluation of MetaClock-physiological predictions on additional longitudinal cohort studies will be necessary to test the reproducibility of enriched association with mortality and morbidity. Finally, expansion of the computational screening pipeline to more exposures and interventions will likely nominate new rejuvenation interventions that can then be experimentally validated and optimized to counter human aging.

We have primarily focused on epigenetic aging clocks, which are by far the most well-represented class of aging clocks. However, recent developments have expanded aging clocks to other data modalities, including proteomics^47,48^, transcriptomics^49,50^, and single-cell and spatial transcriptomics^51,52^. These modality-specific aging clocks provide certain advantages that can be useful when interpreting variability in aging trajectories and biological responses to interventions. Since the MetaClock is modality-agnostic by design, it provides a general framework for integrating multiple models within these emerging data types, and combining complementary modality-specific clocks could further improve the robustness and interpretability of predictions. By mapping subject-specific MetaClock trajectories to subsequent disease onset, functional decline, or intervention responses, future prospective studies will ultimately determine the prognostic value and responsiveness of MetaClock in different settings. Such efforts may then reveal patient subgroups with distinct aging trajectories and pave the towards the guided discovery and design of rejuvenation interventions.

## Methods

### MetaClock-chronological framework and evaluation

#### Component aging clock predictions

Previously published aging clocks (component aging clocks) were accessed through the pyaging Python package (v0.1.30), and their prediction outputs were obtained for each dataset independently^21^. For evaluation purposes, we curated four external test datasets, which were manually checked to be exclusive of samples in the union of the training datasets of all component aging clocks and in the MetaClock training dataset.

#### Ensemble meta-learning models

For the ensemble meta-learning model in the MetaClock, we compared several model choices including Elastic Net, Lasso, Ridge, multilayer perceptron(MLP), random forest(RF), support vector machine(SVM), LightGBM, and two unsupervised ensemble approaches (unweighted mean and a spectral-weighted mean of predicted ages from component aging clocks). All models were implemented using Scikit-Learn^53^, with the exception of the MLP model and LightGBM^54,55^. For Elastic Net, Lasso, and Ridge regression, we selected the regularization factor *α* from 30 logarithmically spaced values between 10*^−^*^5^ and 1 using GridSearchCV with shuffled five-fold cross-validation. Within each fold, we fitted StandardScaler on the training data and applied it to the validation data. We fixed l1_ratio=0.5 for Elastic Net. SVM used a linear kernel with *C* = 1. The random forest comprised 100 trees fitted to bootstrap samples. LightGBM used 100 boosting rounds with at most 31 leaves per tree. The MLP had two hidden layers with 100 and 50 units, each followed by batch normalization, a rectified linear activation, and dropout with probability 0.5. We trained the MLP for 500 epochs using AdamW with a batch size of 128, an initial learning rate of 10*^−^*^3^, and weight decay of 10*^−^*^3^. We used ReduceLROnPlateau to monitor training mean squared error, with a learning-rate reduction factor of 0.2, a patience of 30 epochs, and a relative improvement threshold of 1%. The tree-based models used the original feature values. Performance was measured by MAE and Pearson’s correlation between predicted and chronological age in independent evaluation data. For component model evaluation in Fig. 1c, We omit CausAge since it was an outlier (*MAE* = 75.8 on GSE157131). This could be due to its sensitivity to missing beta value imputation. We used zero imputation for missing beta values throughout the paper.

#### Few-shot evaluation on different DNA methylation arrays and tissues

First, we audited the published training sets of the 16 human component aging clocks to compute the array and tissue composition by sample count for each component clock independently. Composition was calculated only for component aging clocks with sufficiently resolved public training set composition, which yielded 66,697 clock-specific training samples across all component aging clocks. For DNA methylation arrays, approximately 26.9% of instances were measured on EPIC arrays^56^, 64.7% were measured on the Illumina 450K array^57^, and 8.4% were measured on the 27K array^58^. For tissue types, blood was predominantly represented, with saliva, lung, and breast samples accounting for approximately 1.9%, 0.4%, and 0.4% of total samples^3,4,7,13–20^.

Few-shot evaluations were performed for each MetaClock-chronological model in comparison to a matched baseline model that was trained directly on the DNA methylation data using the same model class and hyperparameters. Elastic Net used the same setting of Fig. 1. We use GridSearchCV for SVM, first selecting *C* from 20 logarithmically spaced values between 10*^−^*^5^ and 1 with *ɛ* = 10*^−^*^3^, then selecting *ɛ* from 10 logarithmically spaced values between 10*^−^*^3^ and 1 with *C* fixed at its selected value.

To ensure that baseline models were comparable to the MetaClock, for which feature selection is available in most component aging clocks, within each training fold, we performed feature selection using each the estimated mutual information of each beta value with age and retained the top 1,000 features. Comparisons with MetaClock yielded similar results when we trained the baseline models without feature selection.

#### Few-shot evaluation on different mammalian species

For the species-specific epigenetic aging clocks and the cross-species few-shot evaluation of MetaClock, we used data from the Mammalian Methylation Consortium^23^, which was generated on Mammalian MethylChip40^22^. We calculated relative age using the maximum lifespan reported in the GEO sample metadata and then applied the same log–log transformation used for the universal relative age clock^23^. For sample *i* from species *s*, relative age was first calculated as

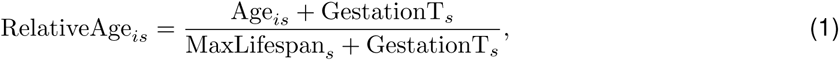

where age, gestation time, and maximum lifespan were expressed in years. Relative age was then transformed as

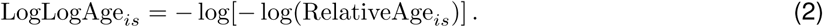

This log-log-transformed relative age was used as the label for component aging clock training and target-species generalization. To ensure sufficient numbers of samples to train aging clocks, we selected all 10 component species with the most samples. The 10 species were *Bos taurus*, *Equus caballus*, *Heterocephalus glaber*, *Homo sapiens*, *Macaca mulatta*, *Canis lupus familiaris*, *Mus musculus*, *Ovis aries*, *Papio hamadryas*, and *Rattus norvegicus*. In each leave-one-species-out round, one species was held out as the target. MetaClock-chronological used predictions from the other nine species-specific component aging clocks and a generic component aging clock trained on the remaining eligible species.

The Elastic Net species-specific component aging clocks, MetaClock-chronological, and paired direct target-species baseline models all use the same hyperparameter search settings as in Fig. 2. Similarly, the SVM MetaClock-chronological models and paired baseline models use the same hyperparameter search settings. We showed each test species’ results in the Supplementary Information with a mean predictor and universal relative age clock.

### Cross-species coefficient analysis

In order to ensure identifiability of species-specific contributions, we did not use concatenated-species predictions from the few-shot evaluation setting. For a given target species *t*, we trained a custom MetaClock-chronological by standardizing the nine component aging clock predictions and using these as input to train a non-negative linear model (LinearRegression with positive=True). Letting *i* index samples from target species *t*, *S_t_* denote the nine component species used for that target, and *z_its_* denote the standardized prediction from component-species clock *s*, we retrieved the target-species prediction as

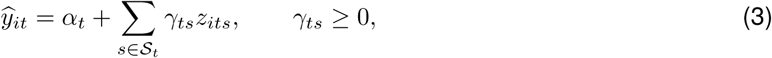

where *α_t_* is the target-specific intercept and *γ_ts_* is the fitted target–component coefficient. Repeating this procedure for all 10 target species yielded 90 unique target–component coefficients, excluding self-pairs.

In order to assess concordance between target–component coefficients and relevant biological dimensions, we computed metrics for evolutionary distance and life-history similarities. The patristic distance between each species pair was computed from the Ensembl species tree^59^ as the sum of branch lengths along the path connecting the two species, and this is then multiplied by a constant factor of 100.

We also computed maximum lifespan and gestation time, which were retrieved from Supplementary Data from Lu et al.^23^. The extracted fields were maximum lifespan in years and gestation or incubation time in days. For each sample pair, we calculated the absolute difference between the two species for each trait.

### MetaClock-physiological framework and evaluation

#### Clinical PhenoAge calculation

Clinical PhenoAge was calculated from chronological age and nine InCHIANTI blood measurements: albumin (g/L), creatinine (*µ*mol/L), glucose (mmol/L), C-reactive protein (CRP; mg/dL), lymphocyte percentage, mean corpuscular volume (fL), red cell distribution width (%), alkaline phosphatase (U/L), and white blood cell count (thousands/*µ*L)^7^. CRP in *µ*g/mL was converted to mg/dL and natural-log transformed. As part of clinical PhenoAge, a linear combination of these covariates is defined as

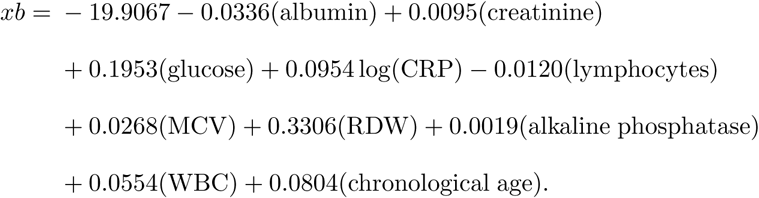

Using this linear combination, the 10-year cumulative hazard and clinical PhenoAge are then computed as

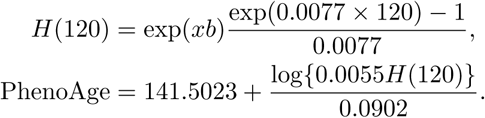

Coefficients and constants are displayed to four decimal places; calculations used the unrounded values. We retained only complete participant profiles with positive CRP from the baseline wave of the InCHIANTI study. After further selecting only profiles with DNA methylation data, we retained 716 DNA methylation measurements from 672 participants. To avoid repeat measurements from the same individual, downstream analyses were restricted to the first DNA methylation-linked profile (smallest ID number) per participant.

#### MetaClock-physiological inputs and out-of-fold prediction

InCHIANTI MetaClock-physiological analyses used 19 fixed component aging clocks^6,7,16,24–28^. For datasets without publicly available sex annotations, we used the biolearn package to impute sex from DNA methylation data^60^. Baseline models were trained directly on the same DNAm data and used all 485,577 available beta values as input. MetaClock-physiological and all baselines used the same setting of Fig. 1.

For the prediction benchmark, outer folds were assigned at the participant level with random seed 0. Participants were distributed among five folds within 10-year chronological-age bins. In each outer iteration, MetaClock-physiological and the matched baseline models were trained on all participants across four of these folds and applied to obtain predictions on the held-out fold. MAE and Pearson’s *r* between predicted and actual physiological age were calculated across all 672 held-out participant-level predictions. DNAm PhenoAge was calculated directly from methylation data using pyaging^21^.

For the biological-age analyses, only baseline wave InCHIANTI DNA methylation data were available to our study, and we did not have access to follow-up studies (e.g. wave 2 and beyond). As such, we were unable to fully reproduce the settings used to train DNAm PhenoAge^7^. We therefore trained and evaluated MetaClock-physiological against baseline models on the same training data.

#### External disease–control analysis

To evaluate whether MetaClock-physiological captures disease-associated signatures of aging, we applied it together with the baseline model and DNAm PhenoAge to seven external DNA methylation datasets^30–36^. These datasets profiling disease and control samples across inflammatory bowel disease^30^, rheumatoid arthritis^31^, obesity^32^, hepatocellular carcinoma^33^, neurodegenerative tauopathy^34^, subclinical atherosclerosis^35^, and systemic lupus erythematosus^36^. We compared the predicted ages between disease and control subjects using 3 models mentioned above (MetaClock-physiological, the baseline model, and DNAm PhenoAge). To correct for age differences between disease and control groups, we fitted an ordinary least-squares regression of predicted PhenoAge *P_im_* on chronological age *A_i_* across all profiles in an independent disease-control dataset, defining the age-residualized score for sample *i* as

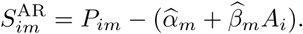

Residuals were calculated separately for each model within each dataset. For disease condition *d* and model *m*, we then computed the disease effect size as

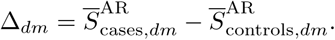

### Mortality analyses

#### Participant-level Cox proportional hazards models

To prevent data leakage in FHS, we excluded the MetaClock-physiological component clocks whose training data included FHS participants and used the remaining five clocks to construct MetaClock-5. Within each cohort, we fitted separate Cox proportional hazards models for MetaClock-physiological (MetaClock-5 for FHS), baseline, and DNAm PhenoAge using CoxPHFitter from lifelines^61^. We modeled all-cause mortality from FHS examination 8 (2,606 participants, 929 deaths) or WHI enrollment (2,127 participants, 894 deaths), with censoring at last contact in FHS or end of follow-up in WHI. Models were adjusted for chronological age, sex, and DNA methylation assay laboratory site in FHS and for chronological age and race in WHI, which only encompassed female subjects.

#### Kaplan–Meier analysis

For each model, we regressed predicted age on chronological age, sex, and DNA methylation assay laboratory site in FHS and on chronological age and race in WHI. Within each cohort, we compared all-cause survival between the lowest and highest 20% of prediction residuals using Kaplan–Meier curves with 95% confidence intervals and a log-rank test in lifelines^61^. Follow-up began at examination 8 in FHS and at enrollment in WHI, with censoring at last contact or end of follow-up respectively.

### Intervention and exposure analysis with MetaClock-physiological

#### Exposure curation in FHS and WHI

We examined associations between exposures and predicted physiological age in the same participants used for the mortality analyses. These included 2,606 participants at examination 8 of the Framingham Heart Study (FHS) Offspring cohort and 2,127 participants at baseline in the Women’s Health Initiative (WHI) BA23 study. Using the cohort data dictionaries, we selected measures of diet, supplement use, smoking, alcohol consumption, physical activity, sleep, and social and environmental exposures. To reduce confounding by indication, we also excluded measures of medication use that primarily identified participants receiving treatment for a specific disease. We obtained 433 candidate interventions in FHS and 428 in WHI (Supplementary Table 6,7).

#### GEO and TranslAGE intervention curation

Human intervention datasets were retrieved from NCBI GEO DataSets^42^. We targeted platforms GPL13534, GPL16304, GPL18809, GPL21145, GPL23976, GPL33022, GPL34056, and GPL34510, covering Illumina HumanMethylation450 and MethylationEPIC records. Each platform query was further constrained to include only the datasets covering *Homo sapiens* with more than 10 samples.

From these datasets, we performed additional filtering to retain only datasets that covered an explicit treatment, exposure, procedure, or intervention and included a corresponding control arm. We further retained datasets where donor identity was annotated and with at least four donors per study arm.

Finally, we filtered these DNA methylation datasets to those that were suitable for epigenetic aging clock application. GEO series matrices or normalized methylation supplements were matched to selected GSM records. We required at least 90% coverage of CpGs that were used in the selected component aging clocks for MetaClock-physiological. Furthermore, we required that the matrix-wide and per-sample finite-beta fractions had to be at least 0.90, at least 99% of finite values had to fall within [0, 1], the median finite beta value had to be at least 0.02, and no more than 95% of finite values could be at or below 0.01. When methylated and unmethylated signals were supplied separately, beta values were calculated as *M/*(*M* + *U* + 100). We applied the same filtering standard and retrieve datasets from TranslAGE platform. After combining data and quality control, we retained 54 datasets and 68 curated interventions/exposures comparisons.

#### Interventions and exposures effect analysis

We applied MetaClock-physiological to the GEO/TranslAGE datasets and WHI dataset, and we applied MetaClock-5 to the FHS study, which excluded component clocks trained on FHS. For the 68 GEO/TranslAGE comparisons across 54 datasets, we adjusted predicted age for chronological age within each dataset. We used two-sided paired *t*-tests for 34 within-donor comparisons and two-sided Welch’s *t*-tests for 34 between-group comparisons.

For FHS and WHI, we compared the mean prediction residuals between exposure and non-exposure groups using the two-sided Welch’s *t*-tests. We adjusted predictions for chronological age, sex, and DNA methylation assay laboratory site in FHS and for chronological age and race in WHI, which was comprised of only female subjects. We applied the Benjamini–Hochberg correction separately to interventions and exposures from three sources.^62^.

### MetaClock feature importance analysis

#### Aggregate CpG importance

In order to measure the aggregate importance of a CpG site to the MetaClock prediction, we calculated CpG importance by convolving the CpG importance from each component aging clock by the importance (fitted coefficient) in MetaClock (implemented using Elastic Net). Let *m ∈ {*chronological, biological*}* index the MetaClock, let *K_m_* denote its component aging clocks with extractable CpG weights, and let *j* index CpGs. We denote the fitted MetaClock coefficient for component aging clock *k* by *β_mk_* and the signed weight of CpG *j* in that component aging clock by *w_kj_*. The aggregate importance used for enrichment was

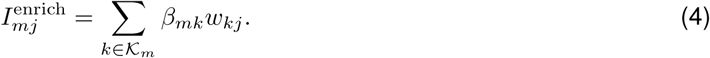

If CpG *j* is absent from a component aging clock, we set *w_kj_* = 0. For principal-component-based clocks^16^, the effective CpG weights were obtained by projecting the fitted principal component coefficients **v***_k_* with the clock rotation matrix **R***_k_*, such that **w***_k_* = **R***_k_***v***_k_*. Components without a unique signed linear mapping from CpGs to their output were excluded from this calculation. We summed the products such that the sign of the aggregate importance indicates the direction of contribution to age prediction, whereas the magnitude of the aggregate importance can be used for ranking the contributions of different CpGs.

#### GREAT regulatory-domain mapping and CpG functional enrichment analysis

Since the component aging clocks were trained across the Illumina 27K, 450K, and Infinium MethylationEPIC v1.0 arrays, enrichment analyses used the union of loci represented on these platforms. The background was constructed from Bioconductor 3.20 annotation packages using minfi::getLocations()^63^. The 27K v1.2 loci were lifted from hg18 to hg19 with the official UCSC chain. After combining each array’s CpGs by probe ID, the union contained 896,980 unique loci.

For each MetaClock, we selected the 1,000 CpGs with the largest positive signed weights and the 1,000 CpGs with the largest negative signed weights as the top and bottom foreground sets respectively. MetaClock-chronological weights were ranked across 79,246 CpGs and MetaClock-physiological weights across 125,867 CpGs. For each model and direction (positive or negative), we used rGREAT::getEnrichmentTable() to perform enrichment analysis of the foreground CpG sites. We used the union of CpG probe loci across three arrays as the background set for GREAT. This analysis was performed for all feature sets with at least five genes and at least five observed hits. We performed enrichment tests using the GREAT region-level binomial test against the restricted union background. Benjamini–Hochberg adjustment was applied within each model-by-direction analysis after the minimum-hit filter (which required pathways to contain at least five hits and five genes), with significant enrichment defined by region-level *FDR <* 0.05^62^.

## Data availability

Data used for MetaClock-chronological training, generalization analyses and intervention screening are available through the NCBI Gene Expression Omnibus (see Supplementary Table 9). The InCHIANTI dataset used for MetaClock-physiological training is under controlled access by the InCHIANTI Steering Committee (https://www.nia.nih.gov/inchianti-study).

## Code availability

All associated code is available at https://github.com/Sun-Aging-Lab/MetaClock.

## Acknowledgements

We thank A.H.S. for helpful discussion and initial exploration. We thank the InCHIANTI Steering Committee for approving access to DNA methylation array data from the InCHIANTI study used in this study. We thank the MIT Office of Research Computing and Data (ORCD) for computing resources.

## Author information

E.D.S. conceived and planned the study. Y.C. implemented the approach and performed all experiments and analyses. E.D.S. and Y.C. wrote the manuscript.

---

**Figure S1:**
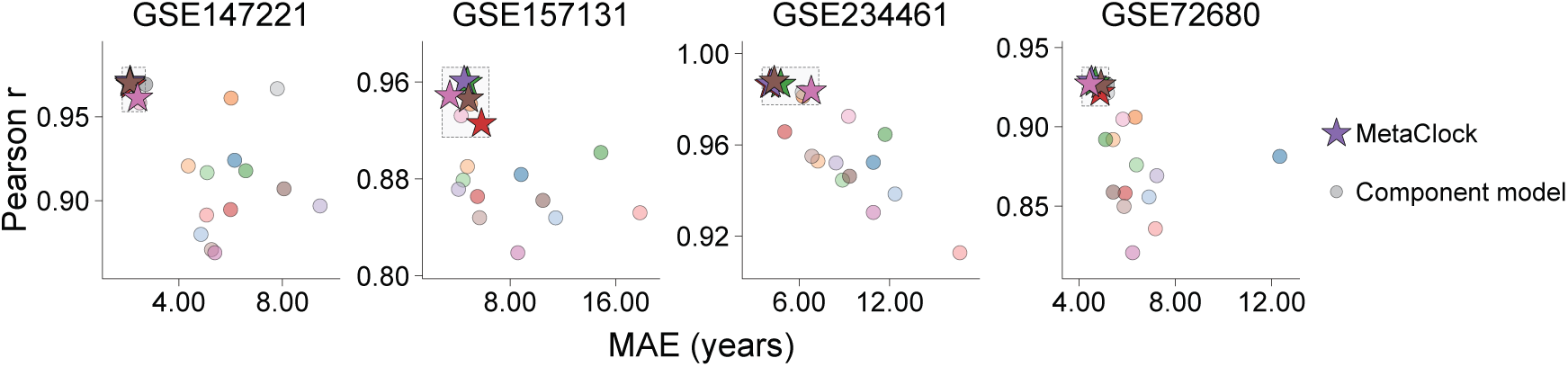
MetaClock-chronological performance is robust to model architecture. Comparison of performance across different model architectures using the mean absolute error (MAE) and Pearson’s *r* between predicted chronological age and actual chronological age across four independent test datasets: GSE147221 (*n* = 679), GSE157131 (*n* = 1218), GSE234461 (*n* = 245), and GSE72680 (*n* = 422). Each star point represents a different MetaClock-chronological architecture, and circle points represent component aging clocks.

**Figure S2:**
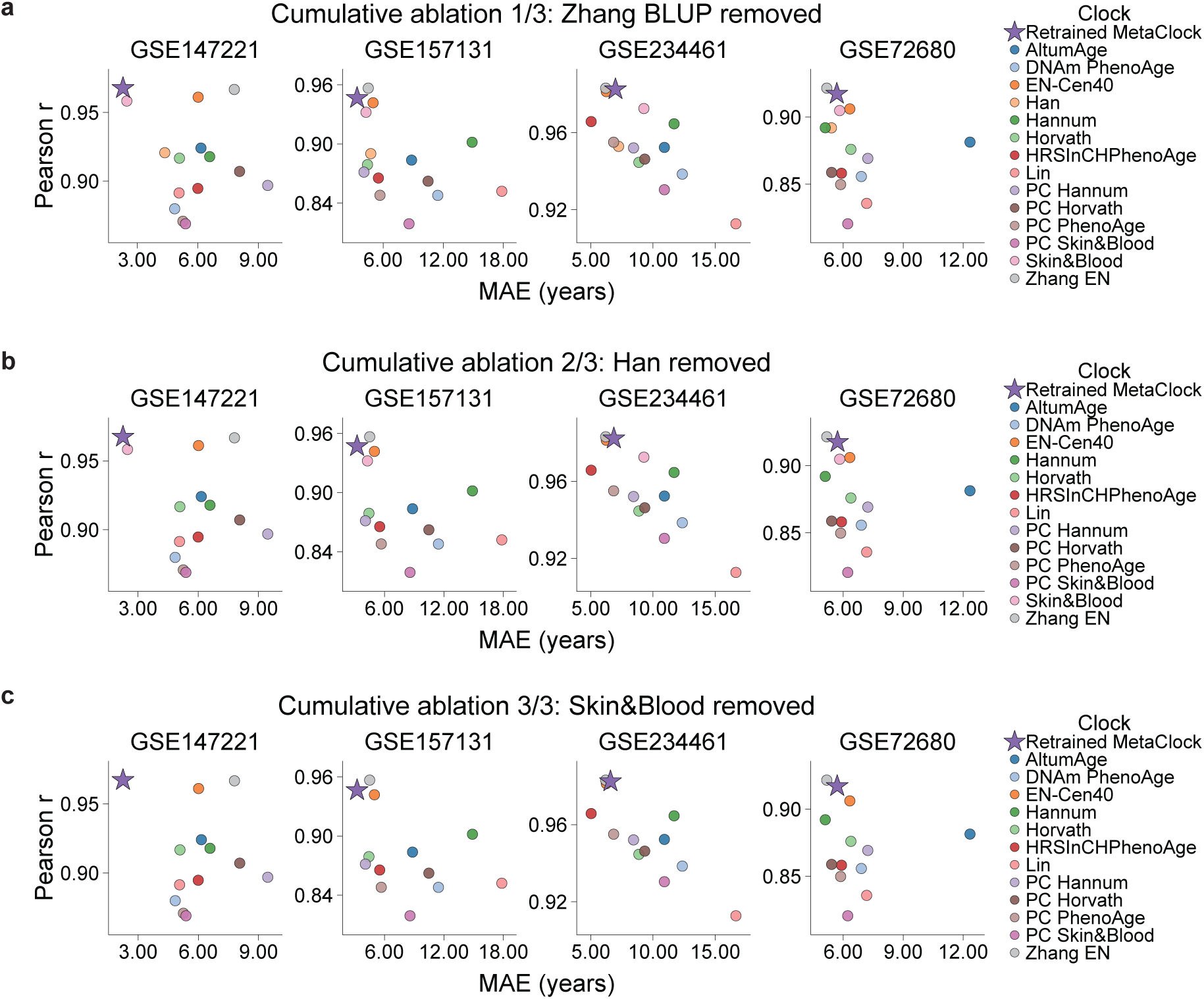
MetaClock-chronological is robust to component aging clock ablations. **a-c,** MetaClock-chronological performance after successive removal of component aging clocks with the lowest MAE. Performance is measured by the mean absolute error (MAE) and Pearson’s *r* between predicted chronological age and actual chronological age across four independent test datasets: GSE147221 (*n* = 679), GSE157131 (*n* = 1218), GSE234461 (*n* = 245), and GSE72680 (*n* = 422). Component aging clock ablations were profiled over three steps: **(a),** Zhang BLUP. **(b),** Zhang BLUP + Han. **(c),** Zhang BLUP + Han + Skin and Blood. Purple stars denote the MetaClock re-trained on non-ablated component aging clocks, and colored circles denote the non-ablated component aging clocks.

**Figure S3:**
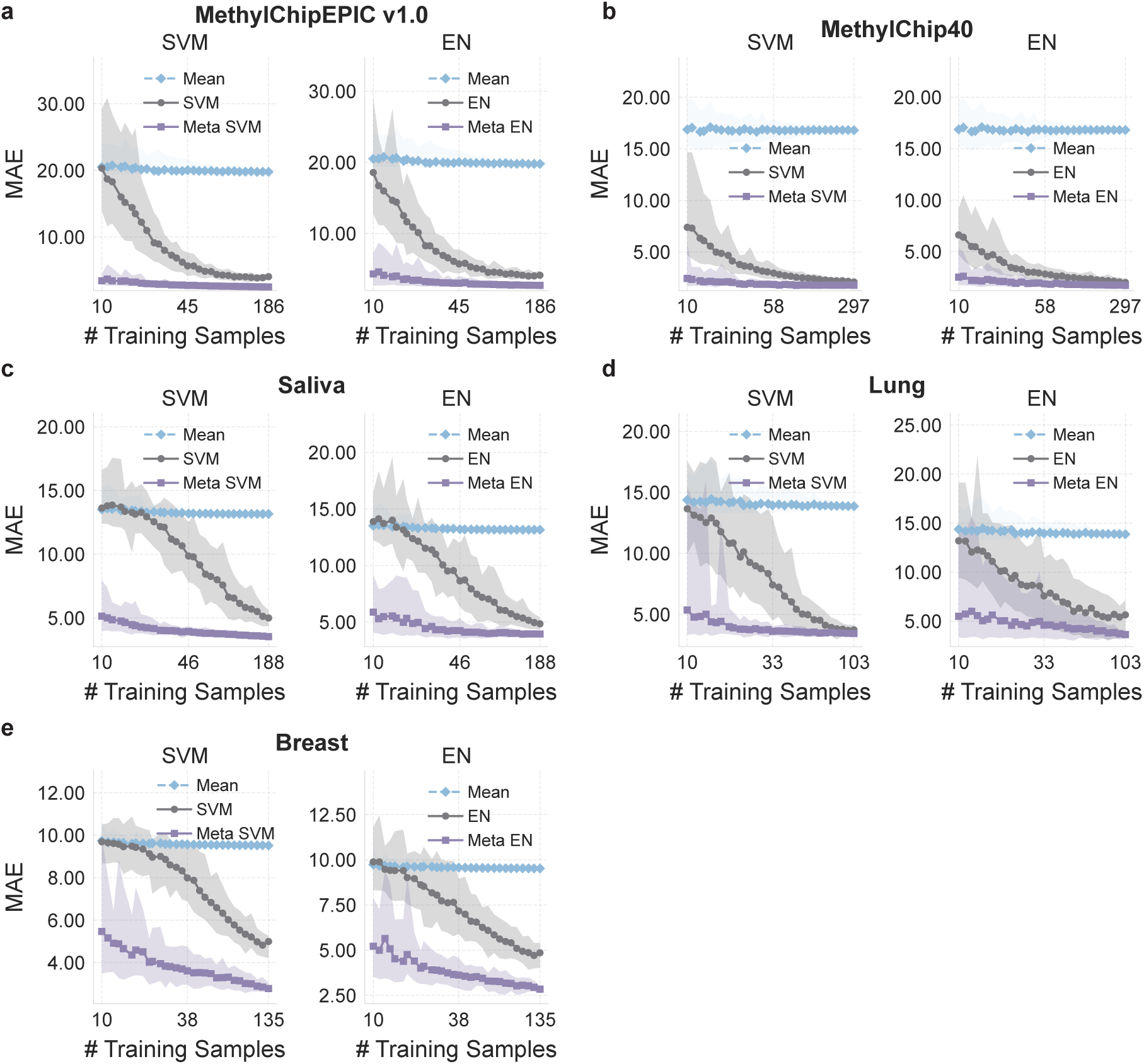
Few-shot generalization on new methylation arrays and tissues. **a-b,** Few-shot generalization performance on different arrays with training dataset mean age baseline as reference. **(a),** Infinium MethylationEPIC v1.0 (GSE234461). **(b),** HorvathMammalMethylChip40 (GSE184221). **c-e,** Few-shot generalization performance on different tissues with mean baseline. **(c),** Saliva (Infinium MethylationEPIC v1.0, GSE232891). **(d),** Lung (Infinium MethylationEPIC v1.0, GSE175458). **(e),** Breast (Infinium MethylationEPIC v1.0, GSE287331). Grey circles denote direct SVM or Elastic Net (EN) models, purple squares denote the corresponding MetaClock models, and light-blue diamonds denote the mean baseline. Lines show the average held-out MAE across 50 subsamples drawn without replacement at each displayed training size (*n* = 50 resamples); shaded regions show empirical 2.5th–97.5th percentiles.

**Figure S4:**
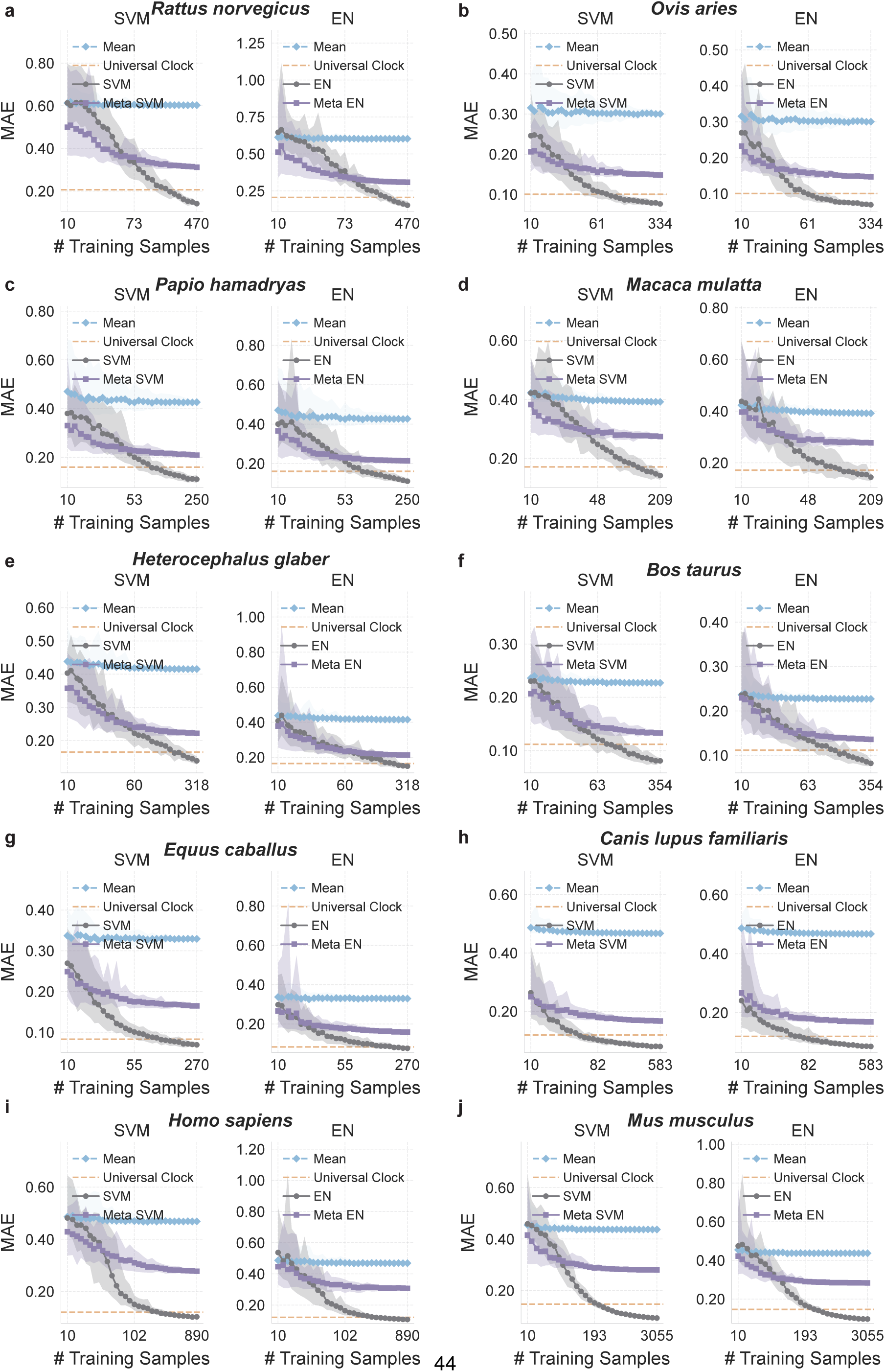
Few-shot generalization on new species. **a-j,** Few-shot generalization performance on different species (HorvathMammalMethylChip40, GSE223748) with mean baseline and universal relative age clock. **(a),** Brown rat (*Rattus norvegicus*). **(b),** Sheep (*Ovis aries*). **(c),** Hamadryas baboon (*Papio hamadryas*). **(d),** Rhesus macaque (*Macaca mulatta*). **(e),** Naked mole rat (*Heterocephalus glaber*). **(f),** Cattle (*Bos taurus*). **(g),** Horse (*Equus caballus*). **(h),** Dog (*Canis lupus familiaris*). **(i),** Human (*Homo sapiens*). **(j),** mouse (*Mus musculus*). Grey circles denote direct models, purple squares denote Meta-Clock models, light-blue diamonds denote the constant-mean predictor, and orange dashed horizontal lines denote universal relative age clock. Lines show the average held-out MAE across 50 subsamples drawn without replacement at each size (*n* = 50 resamples); shaded regions show empirical 2.5th–97.5th percentiles.

**Figure S5:**
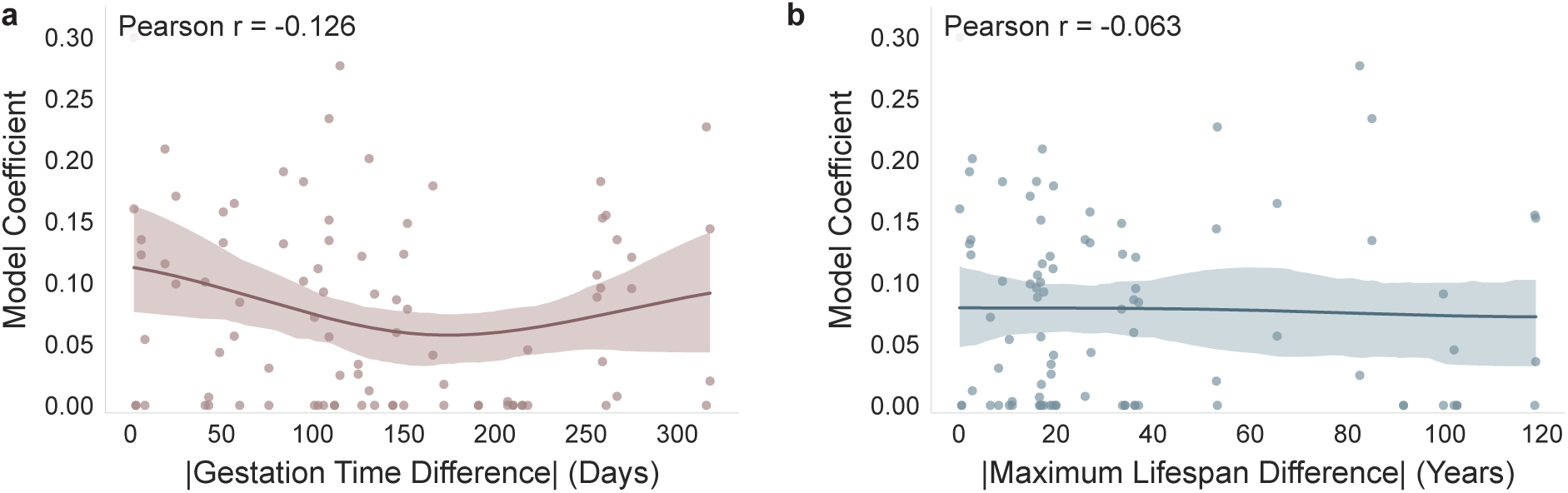
Relation between species attributes and MetaClock coefficients. **a,** Relation between species gestation time and all target–component coefficient compiled across generalized MetaClocks for 10 different target species (Pearson’s *r* = *−*0.126, see Methods). Scatter points denote coefficients; trend line was fitted using cubic basis splines with elastic-net regularization, and the shaded region correspond to 95% intervals from 200 bootstrap refits. **b,** Relation between species maximum lifespan and all target–component coefficient compiled across generalized MetaClocks for 10 different target species (Pearson’s *r* = *−*0.063, see Methods). Same visualization parameters as in (a).

**Figure S6:**
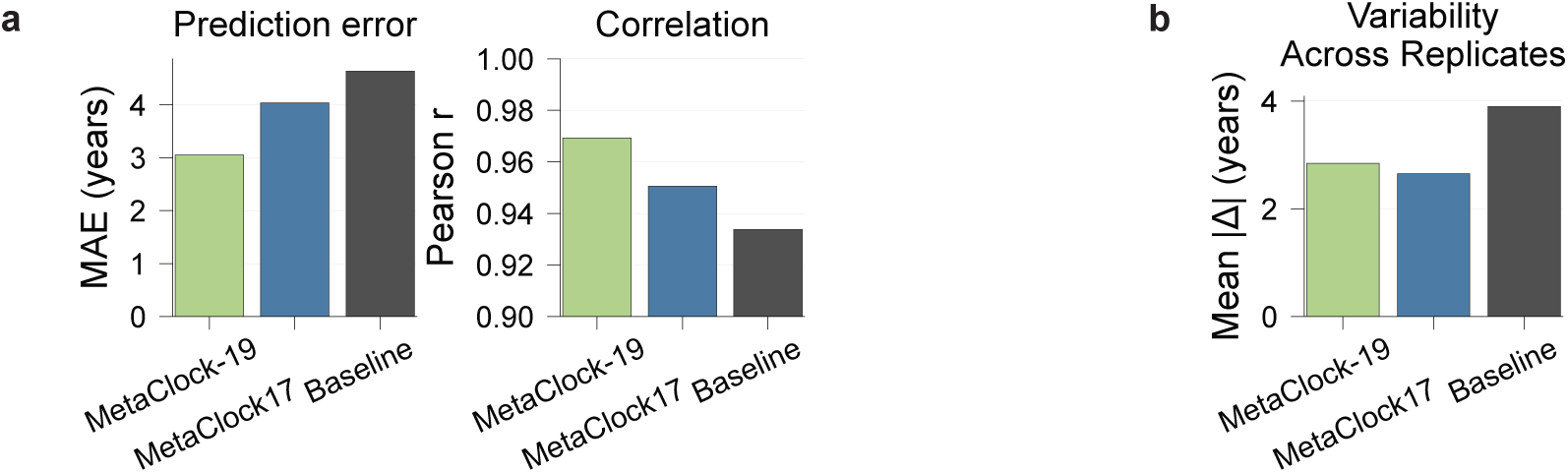
MetaClock performance on physiological age prediction after excluding two component aging clocks. **a,** Comparison of physiological age prediction in InCHIANTI participants (*n* = 672) using MetaClock-physiological with different component aging clocks and baseline models, where performance is measured using mean absolute error (MAE) and Pearson’s correlation between predicted and actual physiological age. **b,** Variability of model predictions across technical replicates as measured by the mean absolute difference between paired predictions from individuals with repeat DNA methylation measures (*n* = 44).

**Figure S7:**
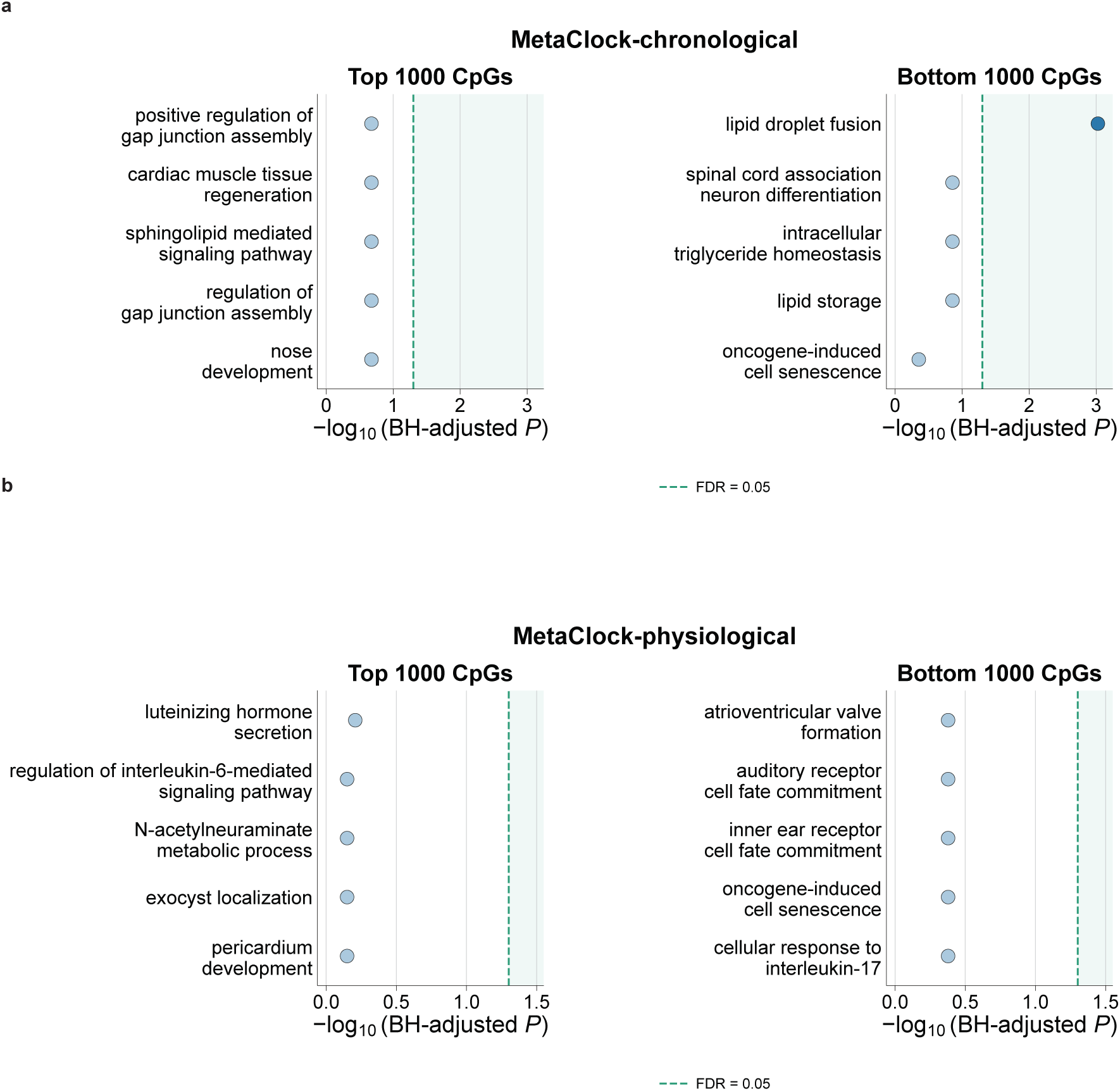
Functional interpretation of MetaClock features. **a-b,** GREAT enrichment of Gene Ontology Biological Process terms among MetaClock CpG weights for the top and bottom 1,000 CpGs ranked by **(a)** MetaClock-chronological weight and **(b)** MetaClock-physiological weight. Enrichment used the restricted 27K, 450K, and Infinium MethylationEPIC v1.0 union background. Each subpanel shows the five terms with the smallest region-level Benjamini–Hochberg-adjusted *P* -values after the minimum-hit filter. The horizontal axis is *−* log_10_ adjusted *P*. Green dashed lines mark FDR = 0.05, and green shading indicates FDR *<* 0.05.

